# AI-Based Early Detection of Alzheimer’s Disease in Mice Using Auditory-Evoked Cortical Potentials

**DOI:** 10.64898/2026.12.24.776669

**Authors:** Imran Iqbal, Hong-Bo Zhao

## Abstract

Synaptic and neuronal dysfunction is an early pathological feature of Alzheimer’s disease (AD), preceding overt neuronal degeneration by many years. Electroencephalography (EEG) reflects neuronal and synaptic activity, but its complex temporal and spectral features make subtle disease-associated signatures difficult to identify. Here, we developed an AI-based analytical platform using self-supervised learning to analyze auditory-evoked cortical potentials (AECPs), cortical EEG responses elicited by auditory stimulation, to identify AD-associated neural dysfunction. AECP recordings were obtained from APP/PS1 and 5xFAD mice, wild-type (WT) littermates, CBA/CaJ normal hearing mice, and C57BL/6J mice with age-related hearing loss. On a held-out test set, the model achieved an overall F1-score of 86.5% and distinguished AD-model mice from control groups, including mice with age-related hearing loss. AD recall was 78.3% at 2–5 months of age, with higher recall in older mice. Comparable results were obtained in APP/PS1 and 5xFAD mice, suggesting that the model captures shared AD-associated neural signatures across distinct AD models. Consistent with early AD-associated functional alterations identified by AI-assisted AECP analysis, immunofluorescence staining revealed amyloid precursor protein accumulation, which is an early AD-associated pathology, in the auditory cortex of two-month-old APP/PS1 mice but not WT mice. Integrated Gradients analysis identified early-latency AECP components within the first 50 ms after stimulus onset as a major source of discriminative information. These findings support AI-assisted AECP analysis as a promising noninvasive approach for early detection and longitudinal assessment of AD-associated neural dysfunction, with potential applications to other neurological disorders.

## 1. INTRODUCTION

Alzheimer’s disease (AD) is the most common form of dementia and represents a major and growing global public health challenge. It is a progressive neurodegenerative disorder characterized clinically by cognitive decline, memory impairment, and executive dysfunction and pathologically by progressive synaptic dysfunction and neuronal degeneration. With the rapid aging of the global population, the prevalence of AD continues to increase. AD-related pathological and functional changes begin years or even decades before overt clinical symptoms emerge. Thus, identifying sensitive biomarkers capable of detecting AD-associated brain dysfunction at the earliest stages is critical for timely intervention, disease monitoring, and the development of effective preventive and therapeutic strategies. However, early detection of AD remains a major challenge.

The auditory system has increasingly been investigated as a source of candidate biomarkers for AD. Hearing loss is associated with cognitive impairment and dementia (Liu et al., 2020; Livingston et al., 2020; Loughrey et al., 2018; Taljaard et al., 2016) and may precede or accompany AD (Johnson et al., 2021; Lin et al., 2011; Liu et al., 2020). Deficits in auditory processing may precede noticeable cognitive symptoms, suggesting that auditory neural responses could provide a functional window into early AD-associated brain dysfunction (Gates et al., 2011; Liu et al., 2020; Livingston et al., 2020).

Pathological hallmarks of AD include extracellular amyloid-β plaques, intracellular neurofibrillary tangles, neuroinflammation, and progressive synaptic and neuronal degeneration (Selkoe & Hardy, 2016). Synaptic and neuronal dysfunction occurs early in the disease process. Electroencephalography (EEG) reflects coordinated neuronal and synaptic activity and is therefore well suited to investigating functional alterations. Auditory-evoked cortical potentials (AECPs) are noninvasive electrophysiological measures of neural responses to acoustic stimulation (Golob et al., 2002; Livingston et al., 2020; Mei et al., 2021). AECPs contain information about auditory processing and cortical network function; auditory event-related potentials can also reflect cognition and attention (Golob et al., 2002).

AECP waveforms are high-dimensional and biologically variable, making subtle disease-associated signatures difficult to identify using conventional analyses. Traditional approaches rely on predefined features that may not capture distributed patterns within electrophysiological signals (Al-Fahoum & Al-Fraihat, 2014; Boonyakitanont et al., 2020; Singh & Krishnan, 2023). Artificial intelligence (AI), particularly machine learning, offers an opportunity to learn informative representations directly from such complex signals.

In this study, we developed a two-phase self-supervised learning (SSL) and downstream classification framework to investigate AD-associated AECP signatures in APP/PS1 and 5xFAD mice, WT littermates, CBA/CaJ normal hearing mice, and C57BL/6J mice with age-related hearing loss. We evaluated group discrimination in a held-out dataset, age-dependent performance, and the waveform components contributing to model decisions. We also examined amyloid precursor protein (APP) immunoreactivity in the auditory cortex to provide complementary histological evidence. This study establishes a preclinical framework for AI-assisted detection and longitudinal assessment of AD-associated neural dysfunction.

## 2. RESULTS

We employed a two-phase analytical framework consisting of self-supervised representation learning (Phase 1) followed by downstream classification (Phase 2) (Fig. 1). In Phase 1, a Barlow Twins-based SSL model (Zbontar et al., 2021) learned representations from multichannel AECP waveforms in Dataset-1 (572 mice) without using class labels in the SSL objective, although group labels were used to construct approximately balanced mini-batches. In Phase 2, the pretrained encoder was adapted to classify four groups in a separate dataset (Dataset-2; 283 mice): AD-model mice (APP/PS1 and 5xFAD pooled), WT littermates, C57BL/6J mice with age-related hearing loss (ARHL), and CBA/CaJ mice with normal hearing. Dataset-2 was divided into fine-tuning and held-out test subsets; no mouse or repeated recording crossed these three partitions (Supplementary Materials).

**Fig. 1.**
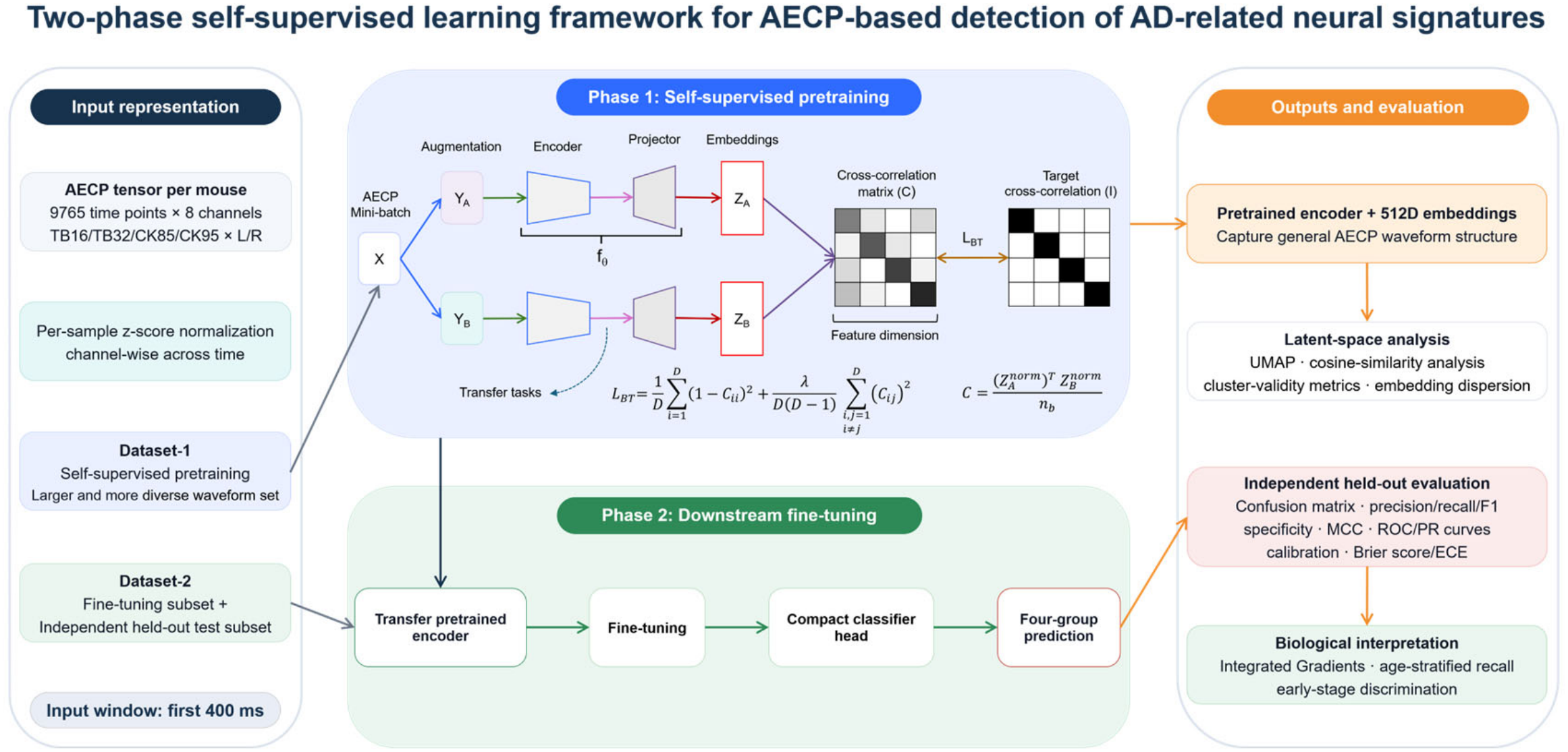
Two-phase self-supervised learning framework for AECP-based detection of AD-associated neural signatures. Schematic overview of the computational workflow. Each auditory-evoked cortical potential (AECP) sample was represented as a tensor of 9765 time points × 8 channels corresponding to the first 400 ms of the recording. The eight stimulus-ear channels comprised 16- and 32-kHz tone bursts (TB16 and TB32) and click stimuli at 85 and 95 dB SPL (CK85 and CK95), each recorded from the left (L) and right (R) ears. Waveforms were standardized by per-sample, channel-wise z-score normalization across time. In Phase 1, Dataset-1 (572 mice) was used for SSL pretraining. Weak and strong waveform augmentations generated two stochastic views of each sample, which were processed by a shared ResNet18-1D encoder and a multilayer perceptron (MLP) projector (4096 output dimensions). The joint objective combined Barlow Twins redundancy reduction with variance and centering regularization. The 512-dimensional encoder representations were retained for downstream and latent-space analyses. In Phase 2, the pretrained encoder was transferred to Dataset-2 (283 mice), comprising 142 fine-tuning and 141 held-out test mice. No mouse or repeated recording crossed the three partitions. The classification head distinguished WT, CBA/CaJ, C57BL/6J, and pooled AD mice (APP/PS1 and 5xFAD). Performance was assessed using classification, discrimination, calibration, age-stratified, and attribution analyses.

### Self-supervised representation learning of AECP waveforms

A one-dimensional ResNet18 encoder (He et al., 2016) coupled with a Barlow Twins objective and a 4096-dimensional projector was trained for 100 epochs on 572 mice aged 1–26 months, each contributing 9765 time points across eight stimulus-ear channels. The learned 512-dimensional encoder representations were evaluated using optimization dynamics, embedding variance, pairwise similarity, and low-dimensional visualization.

The overall pretext loss, Barlow Twins redundancy-reduction term, and variance regularization term decreased rapidly during early training and subsequently stabilized (Fig. 2a). The mean and median per-dimension standard deviations of the encoder embeddings increased and plateaued above the collapse threshold (Fig. 2b), indicating that the learned representations maintained sufficient variance without representational collapse. Pairwise cosine similarity analysis revealed progressive organization of the embedding space (Fig. 2c). At epoch 1, both within-class and between-class similarities were concentrated near 1.0. By epoch 100, within-class similarities remained high (0.9–1.0), whereas between-class similarities decreased substantially (0–0.25). These findings indicate that SSL generated distinct group-related representations while preserving embedding diversity.

**Fig. 2.**
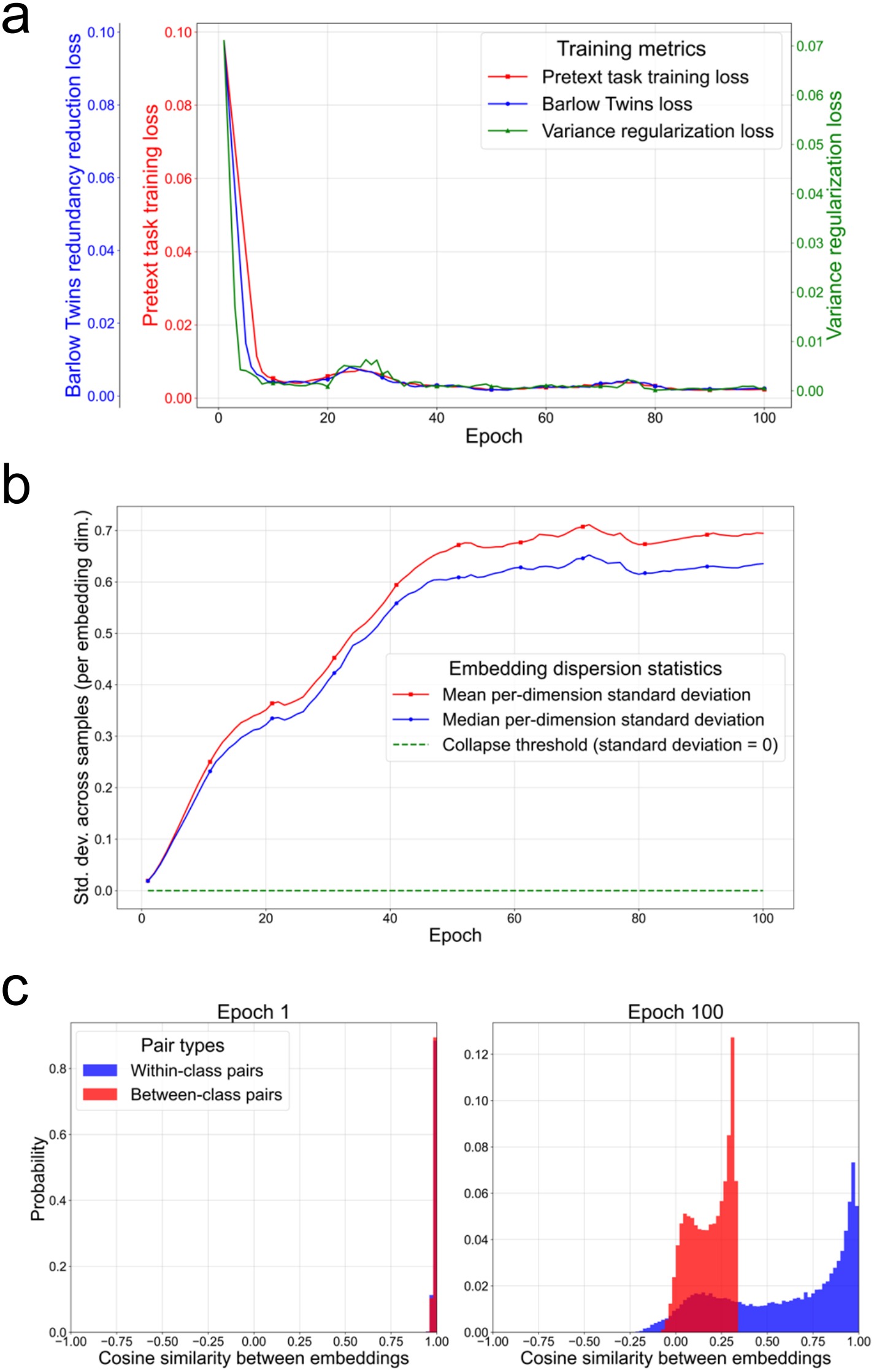
Self-supervised pretraining dynamics, embedding dispersion, and pairwise similarity structure of Barlow Twins-based representation learning from AECP waveforms. **a.** Self-supervised pretraining dynamics across 100 epochs, showing the total training loss, Barlow Twins redundancy-reduction loss, and variance-regularization loss. The losses decreased rapidly during early training and subsequently stabilized, indicating convergence of the self-supervised optimization. The reduction in the Barlow Twins loss reflects increasing agreement between augmented views together with reduced redundancy across learned feature dimensions, whereas the sustained variance-regularization behavior is consistent with maintenance of feature variability during training. **b.** Embedding dispersion across 100 pretraining epochs, quantified by the mean and median per-dimension standard deviation of encoder representations across samples. Both measures increased from initially low values and subsequently stabilized above the zero-variance baseline (green dashed line), indicating that the learned representations maintained variability across samples and did not collapse to constant embeddings. **c.** Distributions of pairwise cosine similarity for within-group and between-group sample pairs at epochs 1 and 100. At epoch 1, the distributions largely overlapped at high cosine-similarity values. By epoch 100, within-group pairs exhibited greater similarity than between-group pairs, indicating the emergence of group-associated structure in the learned representation space despite group identity not being used as a prediction target during self-supervised pretraining. Together, these analyses demonstrate stable optimization, preservation of representational diversity, avoidance of trivial embedding collapse, and progressive emergence of structured latent representations during Barlow Twins-based self-supervised pretraining.

To visualize organization of the learned representations across development and aging, we projected the 512-dimensional embeddings of Dataset-1 into two dimensions using class-guided Uniform Manifold Approximation and Projection (UMAP) (McInnes et al., 2018). Group-associated separation was evident in the 1–3-month pretraining age bin and was maintained across subsequent age groups (Fig. 3a–e). The pooled projection across all ages also showed clear organization (Fig. 3f). The Silhouette score was 0.6858, the Davies–Bouldin score was 0.4428, and the Calinski–Harabasz score was 3427. These indices quantify the structure of the class-guided projection rather than independently validating unsupervised group separation.

**Fig. 3.**
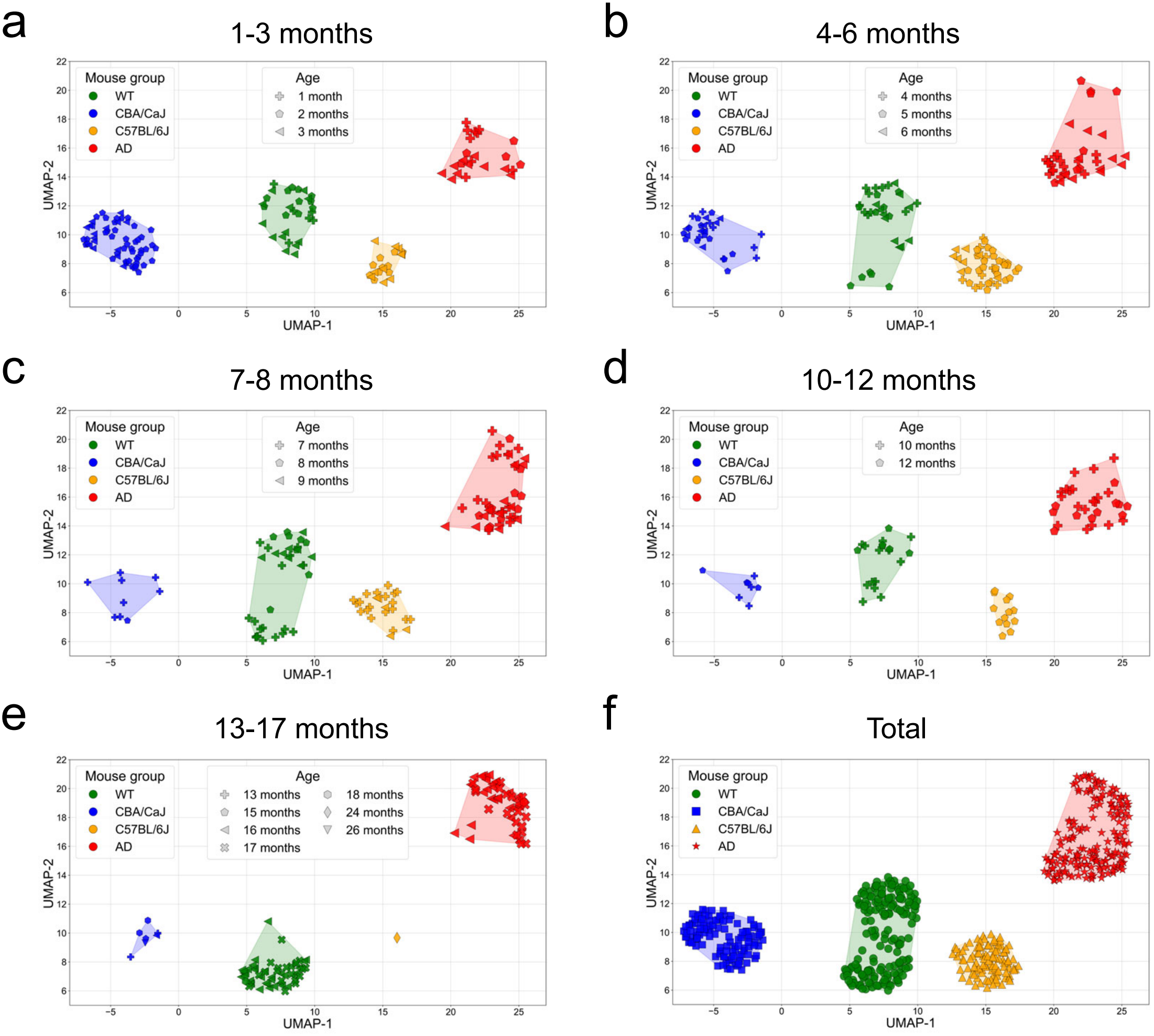
UMAP visualization of self-supervised AECP representations reveals mouse-group-associated organization across age groups. The 512-dimensional AECP embeddings from Dataset-1 were standardized and projected into two dimensions using class-guided UMAP. Data are shown for **a**, 1–3 months; **b**, 4–6 months; **c**, 7–9 months; **d**, 10–12 months; **e**, 13–26 months; and **f**, all ages. Each point represents one mouse. Colors indicate group (WT, green; CBA/CaJ, blue; C57BL/6J, orange; AD, red); marker shapes indicate age in a–e. Shaded convex hulls delimit each group. For the pooled class-guided projection, Silhouette, Davies–Bouldin, and Calinski–Harabasz indices were 0.6858, 0.4428, and 3427, respectively. These visualizations describe pretraining representation structure, not held-out classification.

Together, these analyses indicate that SSL generated structured AECP representations containing group-associated information, providing a basis for downstream classification. The early-age projections are exploratory and distinct from classification performance in the held-out dataset.

### Downstream classification and held-out performance

To evaluate the transferability of the learned representations, the pretrained encoder was fine-tuned using Dataset-2, which comprised 142 mice for fine-tuning and 141 mice for held-out testing. Fine-tuning accuracy approached 100%, whereas held-out test accuracy stabilized at approximately 86–87% (Fig. 4a). Precision-recall analysis yielded average precision (AP) values of 0.94, 0.76, 0.83, and 0.95 for WT, CBA/CaJ, C57BL/6J, and AD mice, respectively, with a micro-average AP of 0.87 (Fig. 4b). Receiver operating characteristic (ROC) analysis yielded corresponding area under the curve (AUC) values of 0.97, 0.94, 0.91, and 0.98, with a micro-average AUC of 0.95 (Fig. 4c). The high AUC of 0.98 for AD indicates strong discrimination of AD-model mice from the other groups. Moreover, the confusion matrix revealed particularly strong classification performance for WT and AD mice, with recall values of 89.2% and 88.6%, respectively (Fig. 4d), suggesting that most misclassifications occurred between the two non-AD inbred strains, CBA/CaJ and C57BL/6J, rather than between AD and non-AD mice.

**Fig. 4.**
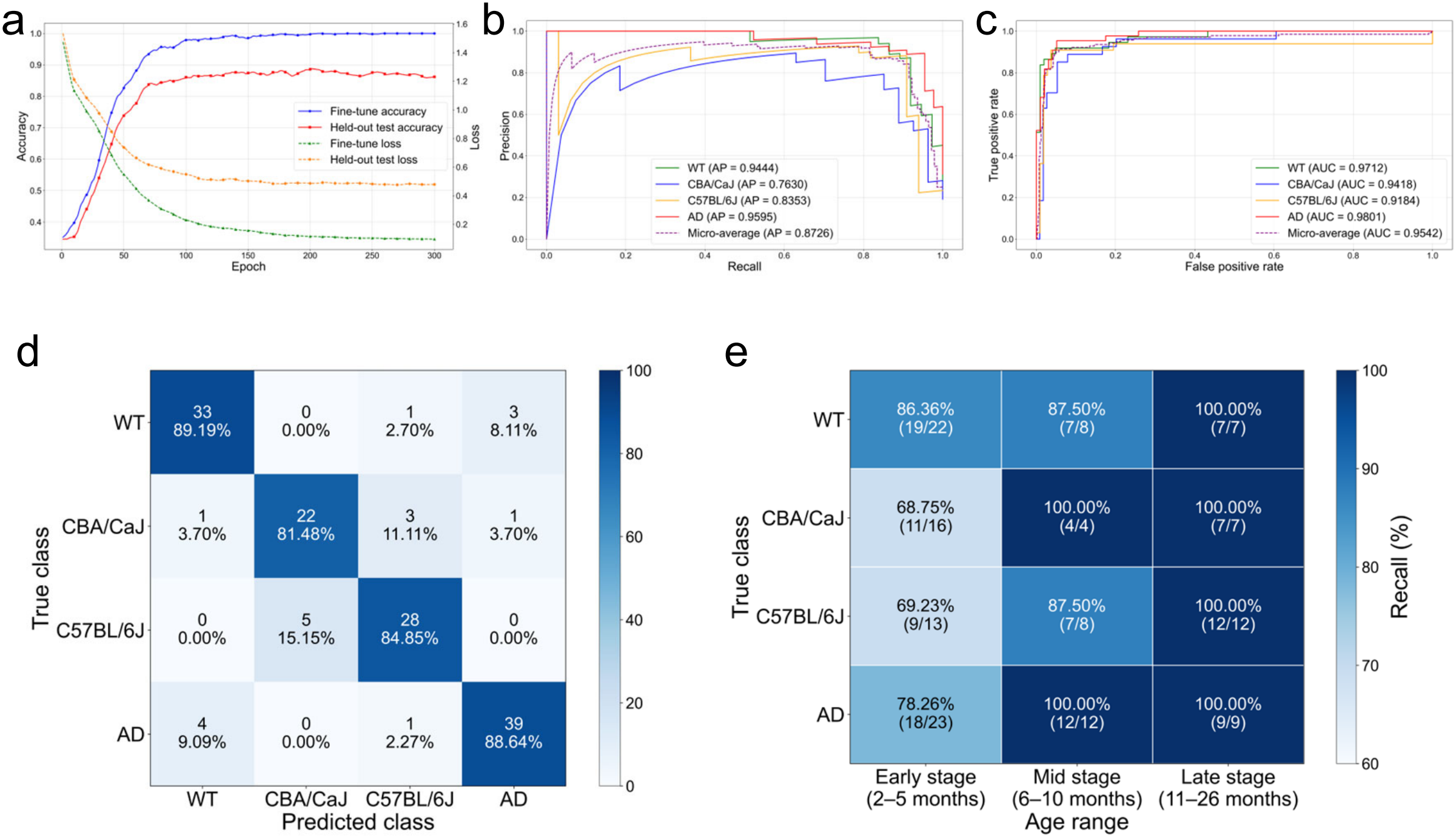
Downstream classification performance and age-stratified detection of AD-associated AECP signatures. **a.** Learning dynamics during 300 epochs of downstream fine-tuning following initialization with the Barlow Twins-pretrained encoder. Fine-tuning accuracy increased rapidly and approached 1.0, whereas held-out accuracy plateaued at approximately 0.86–0.87. Corresponding losses decreased during training, indicating convergence of downstream optimization. **b.** Precision–recall (PR) curves for four-group classification on the held-out test set. Average precision (AP) values were 0.94 for WT, 0.76 for CBA/CaJ, 0.83 for C57BL/6J, and 0.95 for AD, with a micro-average AP of 0.87. **c.** Receiver operating characteristic (ROC) curves for the four mouse groups on the held-out test set. Area under the curve (AUC) values were 0.97 for WT, 0.94 for CBA/CaJ, 0.91 for C57BL/6J, and 0.98 for AD, with a micro-average AUC of 0.95. **d.** Row-normalized confusion matrix showing class-specific performance on the held-out test subset. Recall was high for WT (89.2%) and pooled AD mice (88.6%). **e.** Age-stratified recall by mouse group for 2–5, 6–10, and 11–26 months. Each cell displays recall and the number correctly classified relative to the corresponding sample count. Recall was generally higher in older age groups, although some older subgroups contained few samples. The held-out classification results show discrimination of the four groups, including AD-associated signatures in the youngest age group.

Overall, the model achieved a precision of 86.55%, recall of 86.52%, F1-score of 86.53%, specificity of 95.53%, and Matthews correlation coefficient (MCC) of 0.8186 (Table 1). Among the four groups, AD mice exhibited the highest F1-score (89.65%), with a precision of 90.69%, recall of 88.64%, and specificity of 95.88%. These results demonstrate that the SSL-derived AECP representations support discrimination of AD-model mice from WT controls and mice with age-related hearing loss.

### Age-stratified classification of AD-associated AECP signatures

We evaluated class-wise recall across three age bins (Fig. 4e). In young mice aged 2–5 months, recall was 86.4% for WT, 78.3% for AD, 68.7% for CBA/CaJ, and 69.2% for C57BL/6J, yielding a mean class-wise recall of 75.7%. In mice aged 6–10 months, recall reached 100% for AD and CBA/CaJ and 87.5% for WT and C57BL/6J. In the 11–26-month subset, all four groups had 100% recall, although some subgroup sample sizes were small. These results indicate that AD-associated AECP signatures were detectable in the young held-out age bin and that classification performance was higher in older age bins.

### Prediction confidence and model calibration

To characterize the reliability of model predictions, we examined true-class probabilities, decision margins, and model calibration across age groups (Fig. 5). True-class probabilities generally increased across age bins, with AD and WT mice showing higher probabilities than CBA/CaJ and C57BL/6J mice, particularly at younger ages (Fig. 5a–d). Correct predictions generally exhibited larger decision margins than incorrect predictions, although some errors occurred with high margins (Fig. 5e–h). Calibration analysis showed agreement between predicted confidence and observed accuracy, particularly at high confidence (Fig. 5i). The expected calibration error was 0.0574, and the multiclass Brier score was 0.2201. Together, these results indicate that classification confidence and discrimination generally improve with age and that predicted probabilities are reasonably well calibrated within the evaluated dataset.

**Fig. 5.**
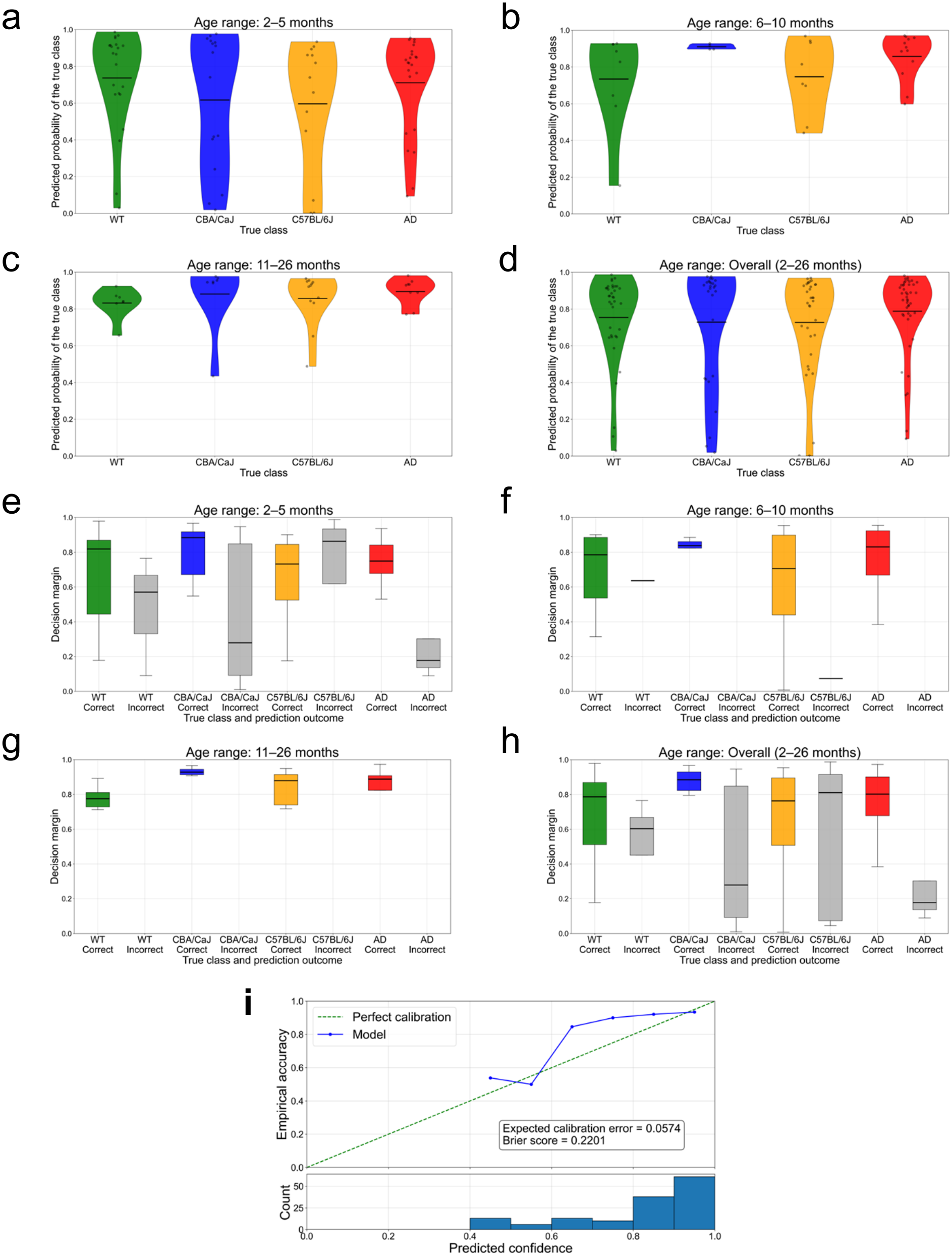
Age-stratified prediction confidence, decision margins, and calibration of the downstream classifier. a–d. Distributions of the predicted probability assigned to the true class for samples in the held-out test set, shown for **a,** 2–5 months (early); **b,** 6–10 months (middle); **c,** 11–26 months (late); and **d,** all ages (2–26 months). Distributions are shown separately for WT, CBA/CaJ, C57BL/6J, and AD groups. Each point represents one AECP sample, violin plots summarize the corresponding distributions, and black horizontal lines indicate the mean. Higher true-class probabilities indicate greater model confidence assigned to the correct class. **e–h.** Decision-margin distributions for correctly and incorrectly classified samples, shown for **e,** 2–5 months; **f,** 6–10 months; **g,** 11–26 months; and **h,** all ages (2–26 months). The decision margin was defined as the difference between the highest and second-highest predicted class probabilities, with larger values indicating greater separation between the predicted class and its nearest competing class. Colored boxplots represent correctly classified samples, gray boxplots represent misclassified samples, and black horizontal lines indicate the median. Correctly classified samples generally exhibited larger decision margins than misclassified samples. In the 11–26-month age group, all samples were correctly classified and exhibited high decision margins. **i.** Calibration analysis of predicted probabilities on the complete held-out test set. The upper panel shows the reliability diagram, with the diagonal representing perfect calibration and the observed curve representing empirical accuracy across confidence bins. The lower panel shows the distribution of predictions across confidence levels. Calibration was quantified using expected calibration error (ECE) and the multiclass Brier score, with lower values indicating closer agreement between predicted probabilities and observed outcomes.

### Early-latency AECP components contribute predominantly to classification

Integrated Gradients analysis of correctly classified held-out samples identified the waveform regions contributing to model predictions (Fig. 6). Across all four mouse groups, the strongest attribution was concentrated within the first 50 ms after stimulus onset, with weaker contributions from subsequent response components. These highly attributed regions corresponded to major early auditory cortical responses (Mei et al., 2021; Postal et al., 2022). Although early-latency components contributed prominently across all groups, the temporal attribution patterns and waveform morphology differed among groups, suggesting that classification relied on group-associated combinations of response timing, amplitude, and waveform shape. These findings identify early auditory cortical responses as a major source of discriminative information in AECP recordings.

**Fig. 6.**
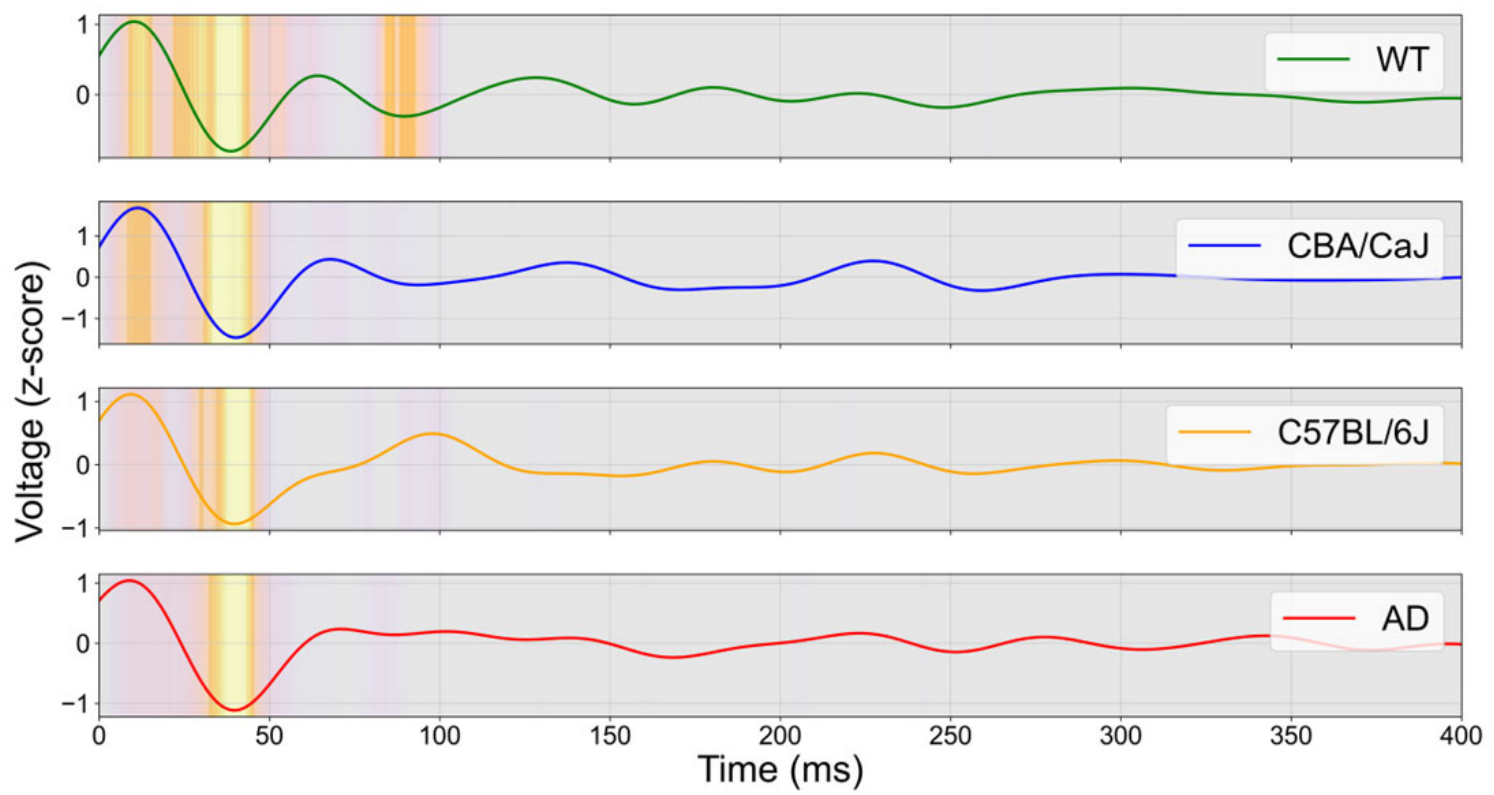
Integrated Gradients identifies temporal regions contributing to AECP classification. Integrated Gradients attribution maps for correctly classified samples from the held-out test set. Colored lines show the mean z-scored AECP waveform across stimulus-ear channels and samples within each group. Absolute attributions relative to a zero baseline were summed across channels, normalized within each sample, averaged by group, and smoothed. Warmer backgrounds indicate greater attribution magnitude. The largest attributions occurred predominantly within the first 50 ms after stimulus onset.

### Comparison of Barlow Twins and SimCLR self-supervised learning frameworks

To evaluate the effectiveness of the Barlow Twins SSL framework, we compared Barlow Twins with SimCLR (Chen et al., 2020) using the same datasets, data partitions, ResNet18-1D encoder, downstream classifier, and fine-tuning strategy. SimCLR achieved overall precision, recall, F1-score, specificity, and MCC of 78.08%, 77.43%, 77.59%, 92.58%, and 0.7042, respectively (Table 1). In comparison, Barlow Twins improved the overall F1-score by 8.94 percentage points to 86.53% and increased the MCC to 0.8186. The performance improvement was evident across all four mouse groups, particularly for AD mice, for which the F1-score increased from 80.00% with SimCLR to 89.66% with Barlow Twins. These results demonstrate that Barlow Twins provided more effective AECP representations than SimCLR under the experimental conditions evaluated.

### Identification of discriminative AECP waveform features

To complement the SSL and Integrated Gradients analyses, we performed a domain-informed waveform feature analysis using XGBoost (Chen and Guestrin, 2016) and Shapley Additive exPlanations (SHAP) (Lundberg and Lee, 2017). Thirty physiologically interpretable features were extracted from each of the eight AECP channels, yielding 240 features per mouse. These features were categorized into eight families: peak amplitudes, peak latencies, peak-to-trough amplitude differences, latency intervals, peak widths, morphology and slope, energy and signal quality, and waveform summary features. XGBoost classifiers were trained on Dataset-1 using 10 bootstrap runs, and SHAP feature importance was evaluated on Dataset-2.

Global feature importance analysis identified the P1–P2 latency interval from the right-ear 95-dB click response as the most influential individual feature, followed by Hjorth complexity from the left-ear 16-kHz tone burst response and P2 amplitude from the left-ear 85-dB click response (Fig. 7a). Several other latency-related and waveform complexity features also ranked highly, indicating that classification relied on multiple aspects of waveform timing and morphology.

**Fig. 7.**
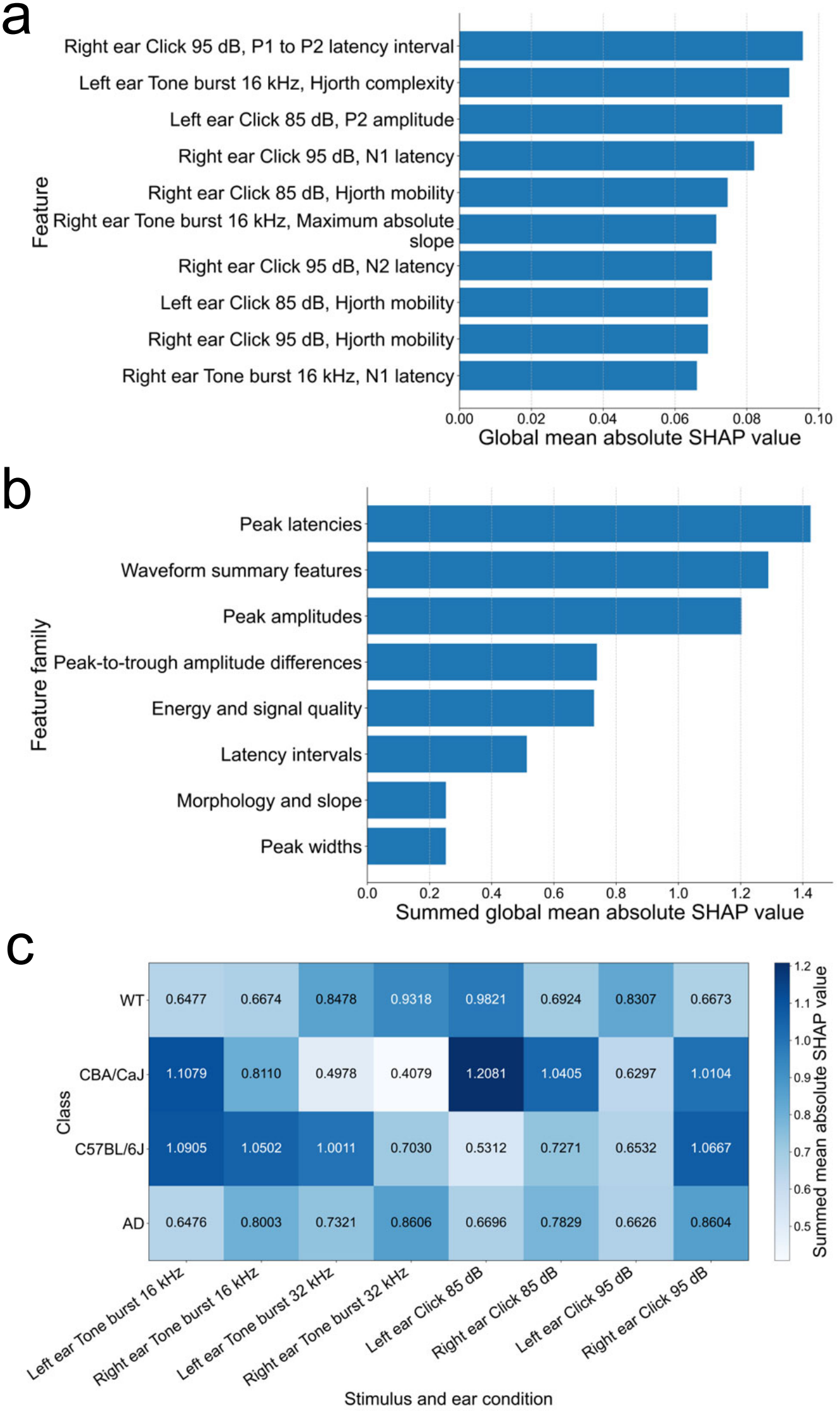
SHAP analysis of a domain-informed AECP feature classifier reveals feature- and stimulus-dependent patterns of group discrimination. **a.** Top 10 individual AECP features ranked by global mean absolute SHAP value. For each feature, mean absolute SHAP values were calculated across Dataset-2 and averaged across 10 bootstrap runs, with larger values indicating greater contributions to model predictions. Highly ranked features included peak latencies, Hjorth waveform-complexity measures, peak amplitudes, and slope-related morphology features, indicating that multiple aspects of AECP timing and waveform characteristics contributed to group discrimination. **b.** SHAP importance summarized across eight predefined feature families. Family-level importance was calculated by summing the global mean absolute SHAP values of features belonging to each family and averaging across 10 bootstrap runs. Peak-latency features showed the greatest aggregate contribution, followed by waveform-summary and peak-amplitude features. Peak-to-trough amplitude differences and energy/signal-quality features showed intermediate contributions, whereas latency-interval, morphology/slope, and peak-width features showed smaller aggregate contributions. **c.** Class- and stimulus-condition-specific SHAP importance across the eight stimulus-ear conditions. For each class and condition, mean absolute SHAP values were summed across the 30 features extracted from the corresponding waveform condition and averaged across 10 bootstrap runs. Rows represent WT, CBA/CaJ, C57BL/6J, and AD groups, and columns represent the eight stimulus-ear conditions; darker cells indicate greater aggregate SHAP importance. WT predictions showed prominent contributions from left-ear 85-dB SPL click and right-ear 32-kHz tone-burst features, whereas AD predictions showed prominent contributions from right-ear 32-kHz tone-burst and right-ear 95-dB SPL click features.

Feature-family analysis revealed that peak latencies contributed most strongly to classification, followed by waveform summary features and peak amplitudes (Fig. 7b). These findings indicate that temporal organization and global waveform characteristics provide important discriminative information beyond conventional amplitude measurements alone.

Class-specific SHAP analysis further revealed distinct feature importance patterns among the four mouse groups (Extended Data Fig. 1). AD classification relied predominantly on click-evoked latency and amplitude features, including N1 latency, P3 latency, and P1 and P2 amplitudes. WT classification was associated primarily with later-latency and spectral features, whereas C57BL/6J and CBA/CaJ classification relied more strongly on combinations of waveform complexity, slope, timing, and amplitude differences. Condition-specific analysis further demonstrated that different mouse groups relied on different combinations of stimulus type, frequency, intensity, and ear-specific responses (Fig. 7c). Together, these results complement the temporal attribution findings by identifying timing and waveform morphology as important discriminative features in a separate feature-based model.

### Early AD-associated pathological alterations in the auditory cortex

To further investigate the biological relevance of the early AD-associated neural signatures identified in AECP recordings, we examined APP immunoreactivity in the auditory cortex (AC). APP immunoreactivity was detected in the AC of APP/PS1 mice as early as two months of age (Fig. 8a,d), whereas no detectable labeling was observed in WT controls under identical staining and imaging conditions (Fig. 8b). By one year of age, prominent APP-immunoreactive plaque-like deposits were observed in the AC of APP/PS1 mice (Fig. 8e, white arrows). These histological findings demonstrate that AD-associated pathological alterations occur in the AC at an early age, consistent with the early emergence of AD-associated neural signatures in AECP recordings.

**Fig. 8.**
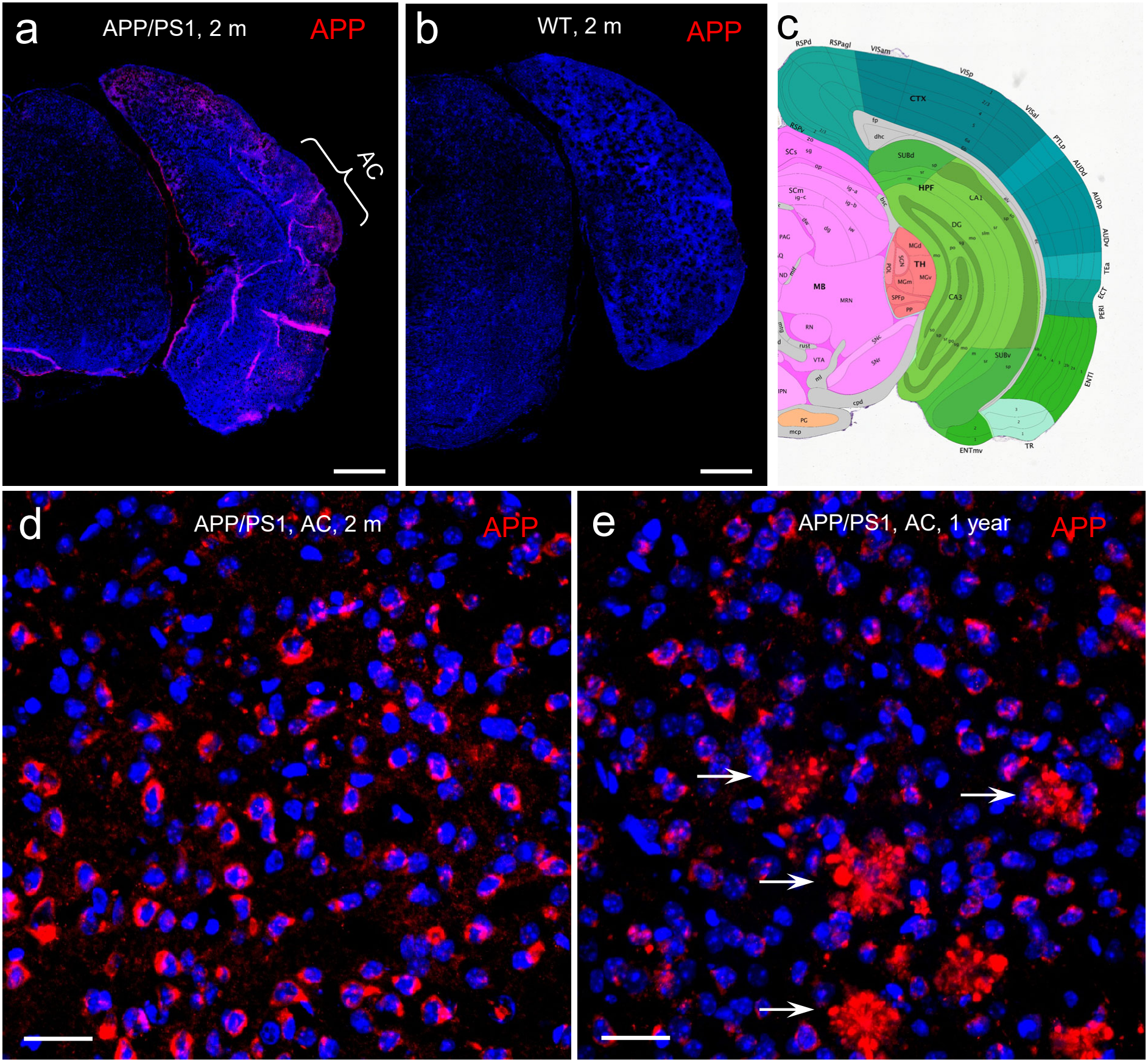
Early expression of amyloid precursor protein (APP) in the auditory cortex (AC) in APP/PS1 AD mice. **a,b**: Immunofluorescent staining for APP in brain slides of 2-month-old APP/PS1 mice and WT mice. Positive labeling for APP is visible in the AC area in APP/PS1 mice (**a**) but not in WT mice (**b**). **c**: A schematic atlas of brain section in the AC. **d**: High-magnification image in the AD AC area. The positive labeling for APP is visible in the AC area in 2-month-old AD mice. **e**: Immunofluorescent staining for APP in the AC area in 1-year-old APP/PS1 AD mice. Arrows indicate AD-typical plaque deposits in the AC of 1-year AD mice. Scale bars: 100 μm in **a,b** and 10 μm in **d,e**.

## 3. DISCUSSION

In this study, we developed an SSL framework to identify early AD-associated neural signatures in complex AECP waveforms (Figs. 1-3). Analysis of 855 mice across three nonoverlapping animal-level partitions yielded strong held-out classification performance, with AD-associated signatures detectable in the 2–5-month age group, higher recall in older mice, and discrimination of AD-model mice from mice with age-related hearing loss (Figs. 4-5). Early APP immunoreactivity in the auditory cortex provided complementary histological evidence (Fig. 8). These findings highlight the potential of AI-assisted electrophysiological analysis for noninvasive assessment of early AD-associated brain dysfunction.

Auditory system dysfunction has emerged as a potential source of early biomarkers of AD, as several studies have reported associations between hearing loss and cognitive decline (Liu et al., 2020; Lin et al., 2011; Livingston et al., 2020; Mei et al., 2021; Taljaard et al., 2016). Auditory-evoked potential abnormalities have been reported in association with aging, hearing impairment, and neurodegenerative diseases (Morrison et al., 2018; Paitel et al., 2021; Tarawneh et al., 2021; Tremblay et al., 2003). Altered auditory-evoked responses have also been observed in mouse models of AD (Mei et al., 2021; Motolese et al., 2024). Together, these studies suggest that AECPs may provide a sensitive physiological measure for investigating early neural dysfunction associated with AD (Gommeren et al., 2021; Näätänen et al., 2007; Tarawneh et al., 2022; Wei et al., 2024). However, the complexity of AECP waveforms and the subtle nature of early disease-associated alterations make their identification challenging using conventional analytical approaches.

Our findings demonstrate that AI can extract discriminative AD-associated neural signatures from complex AECP waveforms. The model achieved an overall held-out F1-score of 86.5% (Fig. 4). In the 2–5-month age group, AD recall was 78.3%, and mean class-wise recall was 75.7% (Fig. 4e). Higher recall and confidence in older mice suggest that group differences become more discriminable with age (Fig. 5), although small older-age subgroups limit the precision of these estimates. Importantly, AD-associated signatures were observed in both APP/PS1 and 5xFAD mice, consistent with shared functional alterations across distinct AD models. Because these lines were pooled into a single AD class, line-specific performance and cross-model validation will be important to establish generalizability beyond the models tested.

The early emergence of AD-associated neural signatures in AECP recordings was further supported by our immunofluorescence staining results. APP immunoreactivity was detected in the AC of APP/PS1 mice as early as two months of age but was not detectable in WT controls (Fig. 8). By one year of age, prominent APP-immunoreactive plaque-like deposits were observed in the AC of APP/PS1 mice. Although a direct causal relationship between APP accumulation and AECP alterations remains to be established, these findings provide complementary histological evidence supporting the biological relevance of the electrophysiological signatures identified by the AI model.

A particularly important finding of this study is the ability of the AI model to distinguish AD-model mice from mice with age-related hearing loss (Figs. 4-5). Age-related hearing loss is highly prevalent in older populations and can alter auditory cortical responses, potentially confounding auditory-based assessments of AD. Moreover, the frequent coexistence of hearing impairment and cognitive decline presents a substantial challenge in developing auditory electrophysiological biomarkers for AD. The ability of the model to distinguish AD-model mice from mice with age-related hearing loss suggests that AECP recordings contain discriminative neural signatures that cannot be explained solely by age-related hearing impairment. This capability is particularly important for potential clinical applications. Nevertheless, further investigations are needed to determine the extent to which these signatures are independent of genetic background, peripheral auditory function, and other age-associated physiological alterations.

Integrated Gradients analysis identified early-latency AECP components within 50 ms after stimulus onset as a major source of discriminative information (Figs. 6-7). The separate XGBoost–SHAP analysis (Fig. 7) complemented these results by highlighting peak latencies, waveform summary features, and peak amplitudes. Together, these findings identify temporal organization and morphology of auditory cortical responses as important group-discriminative characteristics. The attribution analyses identify features associated with model predictions rather than establishing a causal mechanism; the specific cellular and synaptic alterations underlying these responses remain to be determined.

Electrophysiological signals, including EEG, AECPs, and auditory brainstem responses, are inherently high-dimensional, temporally structured, and characterized by substantial biological and technical variability (Banville et al., 2021; Del Pup et al., 2025). Conventional signal processing approaches typically rely on manually selected waveform features, such as amplitude, latency, and spectral power, which may not fully capture the complexity of underlying neural dynamics (Saeidi et al., 2021; Singh & Krishnan, 2023). The Barlow Twins framework learns representations directly from multichannel AECPs while reducing feature redundancy. Its SSL objective does not require class labels, although labels were used for balanced mini-batch construction in this study.

Barlow Twins yielded higher downstream F1-scores than SimCLR under the evaluated conditions (Table I), supporting the choice of representation-learning objective. The utility of SSL relative to supervised training from random initialization and its efficiency at different labeled-data sizes warrant further evaluation. Independent animal cohorts, prespecified model selection, and evaluation in human populations will be needed to establish reproducibility and clinical applicability. This framework may also be applicable to other electrophysiological signals.

**Table I.** Comparison of downstream classification performance between Barlow Twins and SimCLR on the held-out test set. Precision, recall (sensitivity), F1-score, specificity, and Matthews correlation coefficient (MCC) for Barlow Twins and SimCLR are shown by group and overall for the same 141-mouse held-out test subset. Overall precision, recall, F1-score, and specificity are support-weighted across groups and expressed as percentages; overall MCC is multiclass.

| Group | Barlow Twins |  |  |  |  | SimCLR |  |  |  |  |
|  | Precision | Sensitivity (Recall) | F1-score | Specificity | MCC | Precision | Sensitivity (Recall) | F1-score | Specificity | MCC |
|---|---|---|---|---|---|---|---|---|---|---|
| WT | 86.84 | 89.19 | 88.00 | 95.19 | +0.8367 | 76.92 | 81.08 | 78.95 | 91.35 | +0.7123 |
| CBA/CaJ | 81.48 | 81.48 | 81.48 | 95.61 | +0.7709 | 71.43 | 74.07 | 72.73 | 92.98 | +0.6614 |
| C57BL/6J | 84.85 | 84.85 | 84.85 | 95.37 | +0.8021 | 85.71 | 72.73 | 78.69 | 96.30 | +0.7326 |
| AD | 90.69 | 88.64 | 89.65 | 95.88 | +0.8505 | 78.26 | 81.82 | 80.00 | 89.69 | +0.7067 |
| Overall | 86.55 | 86.52 | 86.53 | 95.53 | +0.8186 | 78.08 | 77.43 | 77.59 | 92.58 | +0.7042 |

Finally, a major conceptual advance of this study is the use of AI-assisted electrophysiological analysis to detect early brain functional alterations rather than relying primarily on molecular or structural pathological markers. EEG reflects neuronal and synaptic activity, providing rich information about brain function. By extracting informative neural signatures from complex AECP waveforms, AI-assisted analysis enables the identification of subtle functional abnormalities that may be overlooked by conventional methods. Importantly, AECP recording provides a controlled acoustic input and a repeatable, potentially noninvasive measure of brain function. AI-assisted AECP analysis may therefore complement existing molecular and structural biomarkers for early AD detection, longitudinal monitoring of disease progression, and evaluation of therapeutic efficacy. This approach may also have broader applications in assessing brain dysfunction associated with other neurological disorders.

In conclusion, AI-assisted AECP analysis identified early AD-associated neural signatures in mouse models and distinguished AD-model mice from controls including mice with ARHL. The early APP immunoreactivity in the auditory cortex provides complementary histological evidence. Integrating self-supervised learning with auditory cortical electrophysiology offers a preclinical framework for developing noninvasive biomarkers of neural dysfunction in AD and potentially other neurological disorders.

## 4. METHODS

### Mice and AECP acquisition

AECP recordings were obtained from APP/PS1 (stock no. 004462), 5xFAD (stock no. 006554), WT littermates, CBA/CaJ (stock no. 000654; relatively preserved hearing), and C57BL/6J (stock no. 000664; susceptibility to ARHL) mice. Strains were originally obtained from The Jackson Laboratory (USA). Both AD lines were crossed with CBA/CaJ mice for at least four generations to reduce potential confounding from age-related hearing loss associated with C57BL/6 backgrounds. Both sexes were included, with ages ranging from 1 to 26 months. All experimental procedures were approved by the Yale University Institutional Animal Care and Use Committee (IACUC; protocol no. 2022-20463) and conducted in accordance with NIH guidelines for the care and use of laboratory animals.

AECP recordings were drawn from datasets accumulated in previous studies and acquired as described previously (Mei et al., 2021). Recordings were obtained in a double-walled sound-isolation chamber using a Tucker-Davis Technologies R3 system and ES-1 high-frequency speaker (Alachua, FL, USA). Mice were anesthetized by intraperitoneal injection of a ketamine/xylazine mixture (8.5 mL saline, 1 mL ketamine, and 0.55 mL xylazine; 0.1 mL/10 g body weight). Body temperature was maintained at 37–38°C using an isothermal heating pad.

AECPs were recorded using two subdermal needle electrodes at the vertex and ventrolateral to the stimulated ear, with the ground electrode in the right hindlimb. Clicks or tone bursts were presented at 1 stimulus/s. Responses were acquired over a 400-ms window beginning at stimulus onset with a 0–3-kHz acquisition filter using BioSigRP software (Tucker-Davis Technologies).

Offline processing used a tenth-order digital Gaussian filter with a center frequency of 12.5 Hz and a bandwidth of two octaves (Mei et al., 2021).

### Learning framework and computational workflow

The AECP dataset comprised 855 mice, each contributing a tensor of 9765 time points × 8 stimulus-ear channels over the first 400 ms after stimulus onset. The channels represented left- and right-ear responses to 16- and 32-kHz tone bursts and 85- and 95-dB SPL clicks (TB16-L/R, TB32-L/R, CK85-L/R, and CK95-L/R). Each channel was z-score normalized across time within each mouse by subtracting its temporal mean and dividing by its temporal standard deviation plus ε = 1 × 10⁻⁹. Identical preprocessing was applied to both learning phases.

Dataset-1 comprised 572 mice aged 1–26 months (172 WT, 115 CBA/CaJ, 101 C57BL/6J, and 184 AD). Dataset-2 comprised 283 mice aged 2–26 months (74 WT, 55 CBA/CaJ, 65 C57BL/6J, and 89 AD). APP/PS1 and 5xFAD mice were pooled into the AD class. Dataset-2 was divided into two approximately equal, group-stratified subsets: 142 mice for fine-tuning (37 WT, 28 CBA/CaJ, 32 C57BL/6J, and 45 AD) and 141 mice for held-out testing (37 WT, 27 CBA/CaJ, 33 C57BL/6J, and 44 AD). No mouse or repeated recording contributed to more than one partition. Age-specific counts are provided in Supplementary Data Tables I and II.

In Phase 1, weak and strong stochastic waveform augmentations generated two views of each AECP sample. A shared ResNet18-1D encoder produced 512-dimensional representations, followed by a three-layer multilayer perceptron (MLP) projector with a hidden dimension of 2048 and output dimension of 4096. The projector was used only in pretraining. The objective combined the Barlow Twins redundancy-reduction term with variance and centering regularization (Zbontar et al., 2021; Supplementary Materials, Algorithm 1).

Pretraining used Adam for 100 epochs (base learning rate, 3 × 10⁻⁴; nominal batch size, 32), with warmup, cosine decay, and gradient clipping. Mouse indices were independently shuffled within each group to construct approximately balanced mini-batches, using each mouse once per epoch. Group labels guided batch construction but were not used in the SSL objective. An exponential moving average (EMA) of encoder weights was maintained with a decay coefficient of 0.996. Detailed augmentation and architecture descriptions are provided in the Supplementary Materials.

In Phase 2, a classification head with hidden layers of 256 and 128 units, GELU activations, batch normalization, dropout, and L2 regularization was attached to the pretrained encoder. The encoder was initially frozen; after five epochs, its last five Conv1D layers were unfrozen while encoder batch-normalization layers remained frozen throughout fine-tuning. Training used Adam for 300 epochs (base learning rate, 1 × 10⁻⁴), warmup, cosine decay, gradient clipping, light waveform augmentation, and class-weighted categorical cross-entropy with label smoothing (0.1). The held-out subset was not used to update model weights. The workflow is summarized in Fig. 1; further details are provided in the Supplementary Materials.

### Barlow Twins objective and regularization

The self-supervised pretraining objective was based on the Barlow Twins framework, which learns representations by maximizing agreement between two augmented views of the same sample while reducing redundancy across feature dimensions (Zbontar et al., 2021). Let *Z_A_* and *Z*_B_ denote the projector outputs corresponding to two independently augmented views of the same AECP waveform. After normalization across the mini-batch dimension, the empirical cross-correlation matrix (*C*) between the two representations was calculated as

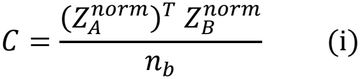

where *n_b_* is the number of samples in the current mini-batch. The objective encourages diagonal elements of *C* to approach 1 and off-diagonal elements to approach 0. In this way, the diagonal terms promote invariance between the two augmented views, whereas the off-diagonal terms penalize redundancy between distinct embedding dimensions.

The Barlow Twins loss was defined as

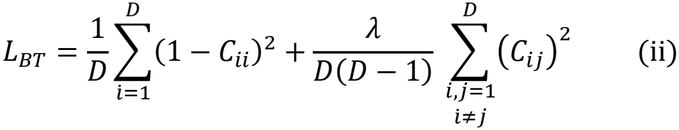

where *D* is the projector output dimension, *C_ii_* and *C_ij_* are diagonal and off-diagonal entries of the cross-correlation matrix, respectively, and *λ* controls the redundancy penalty.

In addition to the Barlow Twins loss, the pretraining objective incorporated variance regularization to discourage representational collapse and maintain sufficient variability across learned feature dimensions. A band-based variance loss was used, penalizing dimensions whose standard deviations were too low or too high relative to a target interval. A small centering term was also added to stabilize the feature distribution. The total self-supervised objective was therefore defined as

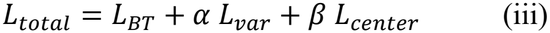

where *α* = 0.1 and *β* = 2 × 10^-3^ in the implementation, providing a practical balance between alignment, diversity and numerical stability during training; the detailed formulations of *L_var_* and *L_center_* are given in Algorithm 1 of the Supplementary Materials.

### Performance evaluation, calibration and model interpretability

Phase 1 encoder embeddings from Dataset-1 were standardized and visualized using class-guided UMAP for the pooled dataset and age-defined subsets. Silhouette (Rousseeuw, 1987), Davies–Bouldin (Davies & Bouldin, 1979), and Calinski–Harabasz (Caliński & Harabasz, 1974) indices were calculated for the pooled two-dimensional projection. These indices characterize the class-guided projection and were not used as independent tests of unsupervised cluster separation.

Downstream performance was assessed on the designated held-out test subset using confusion matrices, precision, recall, F1-score, specificity, multiclass MCC, ROC curves, and precision–recall curves. Overall precision, recall, F1-score, and specificity were support-weighted across classes. Prediction confidence was summarized using true-class probabilities and decision margins (the difference between the two largest predicted probabilities). Calibration was assessed using reliability plots, expected calibration error (ECE), and the multiclass Brier score (Brier, 1950; Guo et al., 2017; Niculescu-Mizil & Caruana, 2005).

Integrated Gradients (Sundararajan et al., 2017) was calculated relative to a zero baseline for correctly classified held-out samples. Absolute attributions were summed across the eight channels at each time point, normalized within each sample, averaged within group, and smoothed for visualization.

Age-stratified recall was calculated separately for each mouse group in the 2–5-, 6–10-, and 11–26-month held-out age bins. Mean class-wise recall was the unweighted mean of the four class-specific recalls.

### Comparison with SimCLR and domain-informed feature analysis

The SimCLR comparison used the same pretraining dataset, Dataset-2 partition, encoder backbone, downstream classification head, fine-tuning strategy, and evaluation metrics as the Barlow Twins framework.

For the independent feature-based analysis, 30 waveform features were extracted per channel: six peak amplitudes (P1–P3 and N1–N3), six peak latencies, four consecutive peak-to-trough amplitude differences, two latency intervals (P1–P2 and P2–P3), two peak half-widths (P1 and P3), maximum absolute slope, four energy and signal-quality measures (energy, envelope variance, baseline root mean square noise, and signal-to-noise ratio), and five waveform summary measures (rectified area, spectral centroid, spectral bandwidth, Hjorth mobility, and Hjorth complexity). This yielded 240 features per sample. XGBoost models were trained on 10 bootstrap resamples of Dataset-1 (572 samples per run), and SHAP values were evaluated on Dataset-2 (283 samples). Global mean absolute SHAP values were averaged across runs; feature-family and condition-level contributions were obtained by summing the relevant feature importances.

### Brain section preparation and immunofluorescent staining

Mice were anesthetized by intraperitoneal injection of a ketamine/xylazine mixture (8.5 mL saline, 1 mL ketamine, and 0.55 mL xylazine; 0.1 mL/10 g) and perfused intracardially with 4% paraformaldehyde for 15–20 min. Brains were removed and postfixed overnight in 4% paraformaldehyde. Following infiltration with 30% glucose for three days with daily solution changes, brains were embedded in OCT (cat. no. 4583, Sakura Finetek USA, Torrance, CA, USA) at room temperature for one day, frozen overnight at −80°C, and cryosectioned at 20 µm (Thermo Electron Corp., Waltham, MA, USA). Sections were mounted on glass slides for staining.

Immunofluorescence staining was performed as previously described (Mei et al., 2021). Brain sections were incubated in a blocking solution containing 10% goat serum, 1% bovine serum albumin (BSA), and 0.5% Triton X-100 in phosphate-buffered saline (PBS) for 1 h at room temperature. The sections were then incubated overnight at 4 °C with a rabbit monoclonal anti-APP primary antibody (clone Y188, ab32136, Abcam, Waltham, MA, USA; 1:500) diluted in the blocking solution. After three washes with PBS, the sections were incubated with the corresponding Alexa Fluor 568-conjugated secondary antibody (Thermo Fisher Scientific, MA, USA; 1:500) for 2 h at room temperature. During the final 15 min of incubation, 4′,6-diamidino-2-phenylindole (DAPI; 0.1 mg/mL, D1306, Molecular Probes) was added to the incubation solution to visualize cell nuclei. After thorough washing with PBS, the sections were mounted with antifade mounting medium (H-1000, Vector Laboratories, CA, USA) and imaged using a Nikon A1R confocal microscope. Brain sections from AD-model and WT mice were processed simultaneously under identical staining conditions and imaged using identical acquisition parameters.

## ACKNOWLEDGEMENTS

This work was financially supported by the National Institutes of Health grants RF1/R01 AG082216 and R01 AG080587 to H.-B.Z.

## DATA AND CODE AVAILABILITY

The data and code are available upon reasonable request.

## COMPETING INTERESTS

The authors declare no competing interests.

## AUTHOR CONTRIBUTIONS

H.-B.Z. conceived the study, supervised the research, did the experiments, and acquired funding.

I.I. developed the computational methodology, performed the computational analyses, and prepared the figures. I.I. and H.-B.Z. drafted the manuscript. Both authors reviewed and approved the final manuscript.

## Notes

### Competing Interest Statement

The authors have declared no competing interest.

