## Supplementary Materials for "AI-Based Early Detection of Alzheimer’s Disease in Mice Using Auditory-Evoked Cortical Potentials"

### *Dataset construction and preprocessing*

AECP signals were exported as text-based waveform files and trimmed to the first 400 ms after stimulus onset. Each mouse contributed a tensor of 9765 time points × 8 stimulus-ear channels: TB16-L, TB16-R, TB32-L, TB32-R, CK85-L, CK85-R, CK95-L, and CK95-R. TB denotes tone bursts at 16 or 32 kHz, CK denotes clicks at 85 or 95 dB SPL, and L/R denote the stimulated ear. The complete dataset had dimensions $N \times 9765 \times 8$, where $N$ is the number of mice.

Each channel was z-score standardized across time within each mouse by subtracting its temporal mean and dividing by its temporal standard deviation plus $\varepsilon = 1 \times 10^{-9}$. This procedure reduced differences in amplitude scale across mice and stimulus conditions while preserving relative waveform morphology. Identical preprocessing was applied to Phase 1 self-supervised learning (SSL) and Phase 2 downstream classification.

Two nonoverlapping datasets were constructed. Dataset-1 was used for Phase 1 SSL pretraining, and Dataset-2 was partitioned for Phase 2 fine-tuning and held-out testing. In the separate domain-informed feature analysis, XGBoost models were trained using Dataset-1 and SHAP feature importance was evaluated using Dataset-2, as described in the main Methods.

Dataset-1 comprised 572 mice aged 1–26 months, each with complete eight-channel recordings: 172 WT, 115 CBA/CaJ, 101 C57BL/6J, and 184 AD-model mice (APP/PS1 and 5xFAD pooled). Its tensor dimensions were $572 \times 9765 \times 8$. Age-specific group counts are provided in Supplementary Table I.

Dataset-2 comprised 283 mice aged 2–26 months: 74 WT, 55 CBA/CaJ, 65 C57BL/6J, and 89 AD-model mice. Its tensor dimensions were $283 \times 9765 \times 8$. Age-specific group counts are provided in Supplementary Data Table II.

Dataset-2 was divided into two approximately equal, group-stratified subsets. The fine-tuning subset contained 142 mice (37 WT, 28 CBA/CaJ, 32 C57BL/6J, and 45 AD); the held-out test subset contained 141 mice (37 WT, 27 CBA/CaJ, 33 C57BL/6J, and 44 AD). No mouse or repeated recording contributed to more than one dataset or downstream subset. Thus, the three partitions were separated at the animal level.

#### *Waveform augmentation strategy for self-supervised representation learning*

The self-supervised pretext task was based on generating two different augmented views of the same input waveform. Let $X \in \mathbb{R}^{T \times C}$ denote the original AECP tensor, where $T = 9765$ and $C = 8$. Two transformed versions, $Y^A$ and $Y^B$, were constructed by applying stochastic signal augmentations tailored to one-dimensional electrophysiological time series.

The weak augmentation branch applied relatively mild temporal shifts, amplitude jitter, Gaussian noise, time warping, and frequency jitter. The strong branch applied masking, local cropping, amplitude perturbation, channel dropout, Gaussian noise, channel-gain jitter, time warping, and frequency jitter.

#### *ResNet18-1D encoder and projector architecture*

The encoder was a one-dimensional ResNet18 (ResNet18-1D; He et al., 2016) adapted for multichannel AECP waveforms. The initial 1D convolution used 64 filters (kernel size, 7; stride, 2), followed by batch normalization, rectified linear unit (ReLU) activation (Nair & Hinton, 2010), and max pooling. Four residual stages contained two blocks each, with channel widths of 64, 128, 256, and 512. Each block contained two 1D convolutions with batch normalization and a shortcut projection when required to match feature dimensions or stride. Global average pooling and a linear embedding layer produced a 512-dimensional representation.

During SSL pretraining, a multilayer perceptron (MLP) projector with three fully connected layers, a hidden dimension of 2048, and an output dimension of 4096 was attached to the encoder. Batch normalization and ReLU activation were applied to intermediate layers, and layer normalization was applied to the final projector output. The projector was used only during pretraining; the 512-dimensional encoder representation was retained for latent-space analysis and downstream classification.

#### *Self-supervised pretraining procedure*

Phase 1 pretraining used Adam with gradient clipping for 100 epochs, a base learning rate of $3 \times 10^{-4}$, and a warmup followed by cosine decay. The nominal batch size was 32. Mouse indices were independently shuffled within each group and assembled into approximately group-balanced mini-batches, using each mouse once per epoch. Group labels guided batch construction but were not included in the Barlow Twins objective or used as prediction targets. The objective combined redundancy reduction with variance and centering regularization (Algorithm 1).

An exponential moving average (EMA) of the encoder weights was maintained during pretraining with a decay coefficient of 0.996. After pretraining, 512-dimensional representations of Dataset-1 were visualized using class-guided Uniform Manifold Approximation and Projection (UMAP; McInnes et al., 2018) for the full dataset and age-defined subsets. Colors indicated mouse-group identity, and marker shapes indicated age within each subset. These projections describe group-associated structure; they do not constitute independent unsupervised validation.

#### *Downstream fine-tuning and held-out evaluation*

The downstream classifier consisted of the pretrained encoder and a compact classification head. Batch normalization and dropout were applied to the encoder output, followed by fully connected layers with 256 and 128 units, Gaussian Error Linear Unit (GELU) activations (Hendrycks & Gimpel, 2016), L2 regularization, batch normalization, and dropout. The final layer generated logits for the four groups: WT, CBA/CaJ, C57BL/6J, and AD.

All encoder layers were initially frozen. After five warmup epochs, the last five Conv1D layers were unfrozen, approximating adaptation of the final residual stage. Encoder batch-normalization layers remained frozen throughout fine-tuning to limit instability associated with the small training set.

The downstream model was trained for 300 epochs on the 142-mouse fine-tuning subset using class-weighted categorical cross-entropy with label smoothing (0.1). Adam was used with a base learning rate of $1 \times 10^{-4}$, warmup, cosine decay, and gradient clipping. Light waveform augmentation included temporal shifts, amplitude jitter, Gaussian noise, channel dropout, and temporal cutout. Classification metrics were calculated on the designated held-out subset of 141 mice, which was not used to update model weights.

**Algorithm 1.** Barlow Twins-based self-supervised pretraining of multichannel AECP waveforms

**Input and hyperparameters**:

- $X = \{x_i\}_{i=1}^{N}$ : AECP dataset, where each sample $x_i$ is a tensor in $\mathbb{R}^{T \times C}$
- $T = 9765$: Number of time points
- $C = 8$: Number of recording channels
- $N = 572$: Number of AECP samples in Dataset-1
- $f_\theta$: ResNet18-1D encoder
- $g_\varphi$: Projector MLP
- $B = 32$: Nominal batch size
- $n_b$: Number of samples in mini-batch $X_b$
- $D = 4096$: Projector output dimension
- $d$: Index of a projector-output dimension, $d \in \{1, \ldots, D\}$
- $E = 100$: Number of training epochs
- $\lambda$: Redundancy-reduction weight in the Barlow Twins loss
- $\tau_{\min}$: Lower target standard deviation
- $\tau_{\max}$: Upper target standard deviation
- $\alpha = 0.1$: Variance-regularization weight
- $\beta = 2 \times 10^{-3}$: Centering-regularization weight
- $\varepsilon$: Numerical stability constant ($1 \times 10^{-9}$ for waveform normalization)
- $A_{\text{strong}}(\cdot)$, $A_{\text{weak}}(\cdot)$: Stochastic augmentation operators

**Output**:

Pretrained encoder $f_\theta^*$

**Procedure**

**Step 1**: Data Normalization

For each AECP sample $x_i$, normalize each channel across time:

$$x_i^{norm}(t, c) = \frac{x_i(t,c) - \mu_{i,c}}{\sigma_{i,c} + \varepsilon}$$

where $\mu_{i,c}$ and $\sigma_{i,c}$ are the mean and standard deviation computed over time $t$ for channel $c$ in sample $x_i$, and $\varepsilon$ is a small numerical stability constant.

**Step 2**: Model Initialization

Initialization parameters:

- Encoder parameters $\theta$
- Projector parameters $\varphi$

**Step 3**: Self-Supervised Training

For epoch = 1 to $E$:

Construct approximately group-balanced mini-batches from the normalized dataset, using group labels only for sampling.

For each mini-batch $X_b$ containing $n_b$ samples:

**Step 3.1**: Generate Augmented Views
Create two stochastic augmented views of the same AECP batch:

$$Y_A = A_{\text{strong}} (X_b)$$

$$Y_B = A_{\text{weak}} (X_b)$$

**Step 3.2**: Feature Extraction
Pass augmented signals through the encoder:

$$H_A = f_\theta (Y_A)$$

$$H_B = f_\theta (Y_B)$$

**Step 3.3**: Projection to Latent Space
Compute projected embeddings:

$$Z_A = g_\varphi (H_A)$$

$$Z_B = g_\varphi (H_B)$$

**Step 3.4**: Batch-wise Standardization of Projector Outputs
Standardize each embedding dimension across the batch:

$$Z_A^{norm}(:,d) = \frac{Z_A(:,d) - \mu_A(d)}{\sigma_A(d) + \varepsilon}$$

$$Z_B^{norm}(:,d) = \frac{Z_B(:,d) - \mu_B(d)}{\sigma_B(d) + \varepsilon}$$

where $\mu_A(d)$ and $\sigma_A(d)$ are the batch-wise mean and standard deviation of the $d$-th embedding dimension in $Z_A$, and $\mu_B(d)$ and $\sigma_B(d)$ are the corresponding quantities in $Z_B$. Here, $Z_A(:,d)$ and $Z_B(:,d)$ denote the $d$-th embedding dimension across all samples in the mini-batch.

**Step 3.5**: Cross-Correlation Matrix
Compute the cross-correlation matrix:

$$C = \frac{(Z_A^{norm})^T \, Z_B^{norm}}{n_b}$$

where $C \in \mathbb{R}^{D \times D}$.

**Step 3.6**: Barlow Twins Loss

$$L_{BT} = \frac{1}{D} \sum_{i=1}^{D} (1 - C_{ii})^2 + \frac{\lambda}{D(D-1)} \sum_{\substack{i,j=1 \\ i \neq j}}^{D} \left(C_{ij}\right)^2$$

The diagonal terms encourage agreement between augmented views; the off-diagonal terms reduce redundancy across projector output dimensions.

**Step 3.7**: Variance Regularization

$$\sigma_A(d) = std_B(Z_A(:,d)), \; \sigma_B(d) = std_B(Z_B(:,d))$$

$$\begin{aligned} L_{var} &= mean_d\big(ReLU(\tau_{\min} - \sigma_A(d)) + 0.5 \, ReLU(\sigma_A(d) - \tau_{\max})\big) \\ &+ mean_d\big(ReLU(\tau_{\min} - \sigma_B(d)) + 0.5 \, ReLU(\sigma_B(d) - \tau_{\max})\big) \end{aligned}$$

This discourages representation collapse and overly dispersed embeddings. Here, $std_B(\cdot)$ and $mean_B(\cdot)$ denote the standard deviation and mean computed over the batch dimension, and $mean_d(\cdot)$ denotes the mean computed over embedding dimensions $d$.

**Step 3.8**: Centering Regularization

$$\mu_A(d) = mean_B(Z_A(:,d)), \; \mu_B(d) = mean_B(Z_B(:,d))$$

$$L_{center} = mean_d \, (\mu_A(d)^2) + mean_d \, (\mu_B(d)^2)$$

The centering term penalizes nonzero mean projector outputs.

**Step 3.9**: Total Loss

$$L_{total} = L_{BT} + \alpha \, L_{var} + \beta \, L_{center}$$

**Step 3.10**: Parameter Update

Compute gradients of $L_{total}$

Update encoder and projector parameters using Adam (with gradient clipping and the learning-rate schedule described above).

Update the EMA of encoder weights using a decay coefficient of 0.996.

Repeat for all mini-batches and epochs.

**Step 4**: Output

Return the pretrained encoder for representation analysis and downstream fine-tuning:

$$f_\theta^*$$

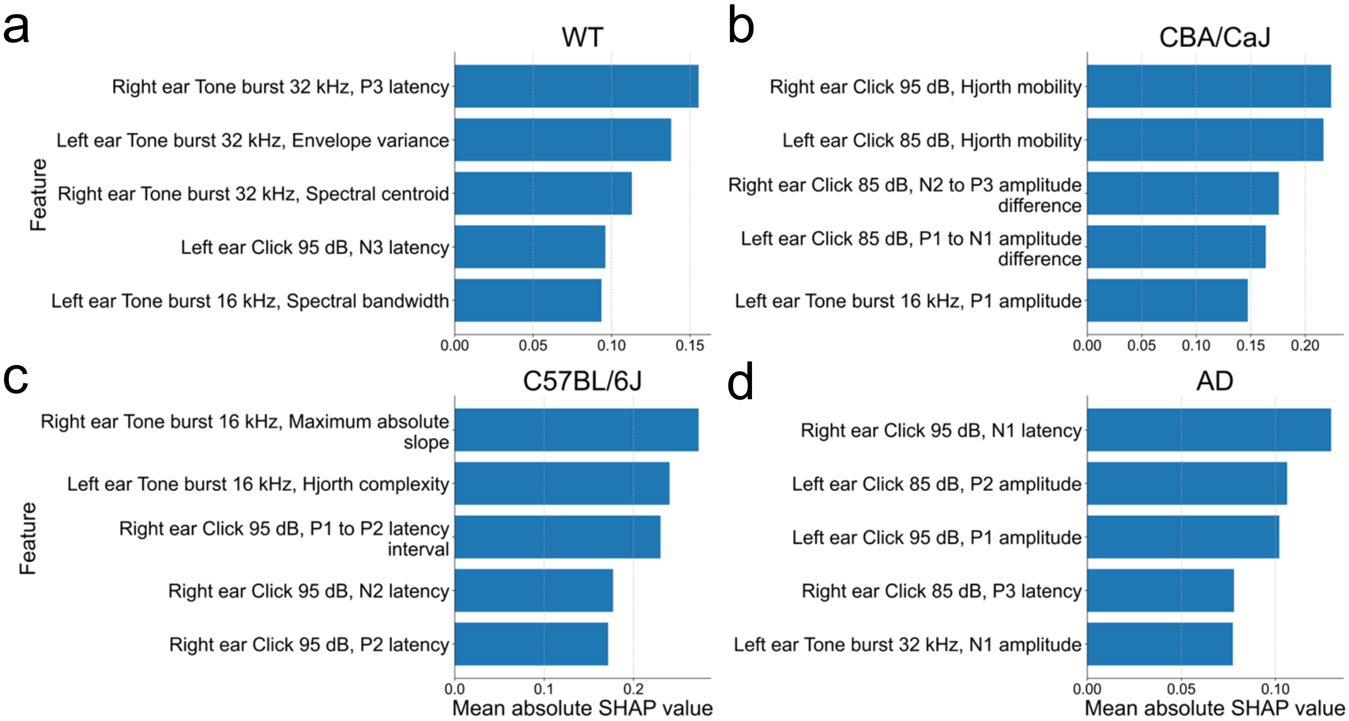



**Supplementary Fig. 1**. Class-specific SHAP analysis reveals distinct domain-informed AECP feature profiles across mouse groups. **a–d.** Class-specific mean absolute SHAP values for WT (a)**,** CBA/CaJ (b)**,** C57BL/6J (c), and AD (d). Each panel shows the five highest-ranking features of the corresponding XGBoost class output, evaluated on Dataset-2 and averaged across 10 bootstrap runs. Larger values indicate greater attribution magnitude.

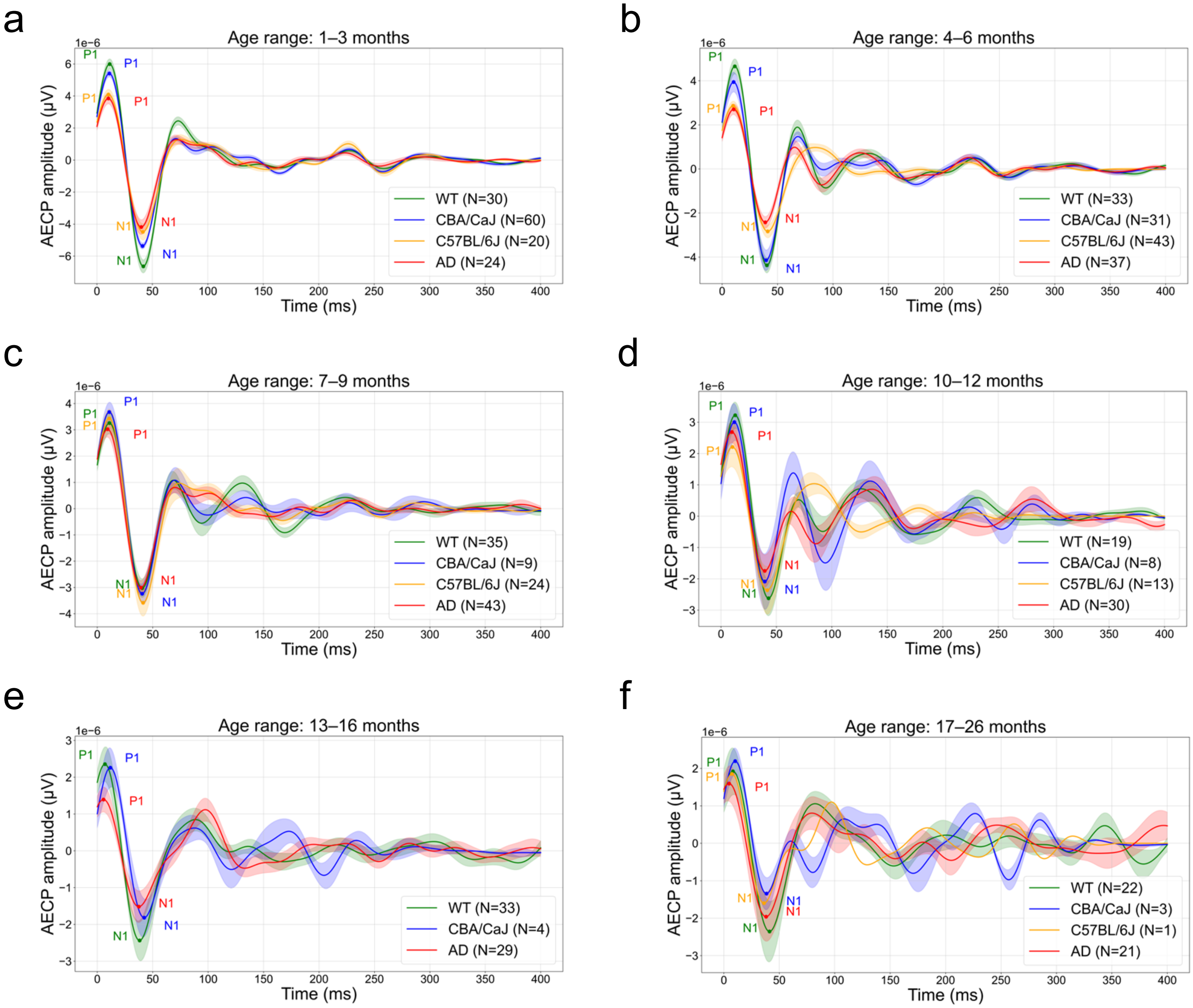


**Supplementary Fig. 2.** Group-averaged auditory-evoked cortical potential (AECP) waveforms across age ranges in Dataset-1. **a,** 1–3 months; **b,** 4–6 months; **c,** 7–9 months; **d,** 10–12 months; **e,** 13–16 months; and **f,** 17–26 months. Each AECP waveform was generated by averaging the eight recordings across stimulus and ear conditions, and group-level mean waveforms were subsequently calculated for WT, CBA/CaJ, C57BL/6J, and AD mice available within each age group. Solid lines represent group means, and shaded regions indicate ± SEM. The horizontal axis represents time after stimulus onset (ms), and the vertical axis represents cortical potential amplitude (μV). The first positive peak (P1) and first negative trough (N1) are indicated for each group. Across age groups, the waveforms retained a recognizable early auditory-evoked response while exhibiting group-associated differences in amplitude and waveform morphology. Differences were apparent in the early P1–N1 response and, particularly at later ages, in waveform components following N1. Because some mouse groups contained relatively small numbers of samples in the older age ranges, these patterns should be interpreted in the context of the corresponding sample sizes.

**Supplementary Table I**. Age-wise composition of Dataset-1 used for Phase-1 self-supervised pretraining.

| Age (months) | WT | | CBA/CaJ | C57BL/6J | AD | | Total |
| --- | --- | --- | --- | --- | --- | --- | --- |
| | APP/PS1 littermates | 5xFAD littermates | | | APP/PS1 | 5xFAD | |
| 1 | 5 | 1 | 0 | 0 | 3 | 6 | 15 |
| 2 | 11 | 0 | 44 | 10 | 5 | 0 | 70 |
| 3 | 13 | 0 | 16 | 10 | 10 | 0 | 49 |
| 4 | 11 | 0 | 9 | 10 | 17 | 0 | 47 |
| 5 | 6 | 5 | 13 | 25 | 4 | 4 | 57 |
| 6 | 11 | 0 | 9 | 8 | 12 | 0 | 40 |
| 7 | 6 | 12 | 8 | 19 | 12 | 7 | 64 |
| 8 | 7 | 1 | 1 | 0 | 9 | 2 | 20 |
| 9 | 9 | 0 | 0 | 5 | 9 | 4 | 27 |
| 10 | 7 | 6 | 4 | 0 | 10 | 9 | 36 |
| 12 | 6 | 0 | 4 | 13 | 11 | 0 | 34 |
| 13 | 0 | 0 | 2 | 0 | 0 | 0 | 2 |
| 15 | 0 | 0 | 1 | 0 | 0 | 0 | 1 |
| 16 | 0 | 33 | 1 | 0 | 0 | 29 | 63 |
| 17 | 0 | 21 | 0 | 0 | 0 | 20 | 41 |
| 18 | 0 | 1 | 2 | 0 | 0 | 1 | 4 |
| 24 | 0 | 0 | 0 | 1 | 0 | 0 | 1 |
| 26 | 0 | 0 | 1 | 0 | 0 | 0 | 1 |
| Total | 92 | 80 | 115 | 101 | 102 | 82 | 572 |
| | 172 | | | | 184 | | |

Age distribution of Dataset-1 used for SSL pretraining. Counts are shown for WT, CBA/CaJ, C57BL/6J, and AD groups. WT includes APP/PS1 and 5xFAD littermate controls; AD includes APP/PS1 and 5xFAD transgenic mice. Dataset-1 comprised 572 complete eight-channel AECP samples.

**Supplementary Table II**. Age-wise composition of Dataset-2 used for Phase-2 downstream fine-tuning and held-out evaluation.

| Age (months) | WT | | CBA/CaJ | C57BL/6J | AD | | Total |
| --- | --- | --- | --- | --- | --- | --- | --- |
| | APP/PS1 littermates | 5xFAD littermates | | | APP/PS1 | 5xFAD | |
| 2 | 0 | 0 | 15 | 10 | 0 | 0 | 25 |
| 3 | 6 | 0 | 10 | 0 | 5 | 0 | 21 |
| 4 | 8 | 2 | 2 | 0 | 4 | 2 | 18 |
| 5 | 0 | 27 | 3 | 15 | 0 | 35 | 80 |
| 6 | 4 | 5 | 0 | 0 | 6 | 7 | 22 |
| 7 | 2 | 0 | 3 | 11 | 4 | 0 | 20 |
| 9 | 7 | 0 | 1 | 5 | 6 | 0 | 19 |
| 10 | 0 | 0 | 6 | 0 | 0 | 0 | 6 |
| 11 | 0 | 0 | 4 | 0 | 0 | 0 | 4 |
| 12 | 5 | 0 | 4 | 9 | 5 | 0 | 23 |
| 13 | 0 | 0 | 2 | 5 | 0 | 0 | 7 |
| 14 | 4 | 0 | 0 | 4 | 10 | 3 | 21 |
| 15 | 0 | 0 | 1 | 6 | 0 | 0 | 7 |
| 16 | 3 | 0 | 1 | 0 | 2 | 0 | 6 |
| 18 | 0 | 0 | 2 | 0 | 0 | 0 | 2 |
| 24 | 1 | 0 | 0 | 0 | 0 | 0 | 1 |
| 26 | 0 | 0 | 1 | 0 | 0 | 0 | 1 |
| Total | 40 | 34 | 55 | 65 | 42 | 47 | 283 |
| | 74 | | | | 89 | | |

Age distribution of Dataset-2, comprising 283 complete eight-channel AECP samples divided into fine-tuning and held-out test subsets. WT includes APP/PS1 and 5xFAD littermate controls; AD includes both transgenic lines.
